# Chronic Exposure to Near-Physiological Cadmium Promotes Prostate Cancer Aggressiveness: Integrated in vitro, Xenograft, and Transcriptomic Evidence

**DOI:** 10.64898/2026.11.30.770344

**Authors:** Rama Saad, Marta Ramos Soares Ribeiro, Mohamed Ali Hussein, Nazanin Kiani Fard, Ramya Prabhu, Paul F. Lindholm, Gnanasekar Munirathinam, Sushma Kaul, Sekhar Reddy, Maarten C. Bosland, André Kajdacsy-Balla

## Abstract

**Background:** Cadmium is an established human carcinogen that is implicated in prostate cancer carcinogenesis. However, most studies have relied on supraphysiological concentrations and 2D cultures. The impact of environmentally relevant Cd exposure on human prostate cancer (PCa) progression remains poorly defined.

**Methods:** The effects of near-physiological Cd concentrations on PCa aggressiveness were evaluated using 3D models, adhesion, migration, and invasion assays, and xenografts. Transcriptomic alterations associated with Cd-induced tumor progression were assessed by RNA sequencing.

**Results:** Cd significantly increased spheroid growth in RWPE-2 and LAPC-4 cells at nanomolar concentrations. Cd exposure enhanced early cell adhesion and migration at concentrations as low as 0.5, 1, and 10 nM in PC-3 cells. Additionally, Cd increased cell invasion in PC-3 cells at 10 nM concentration which was associated with activation of p38. Mice receiving 20 ppm CdCl₂ in drinking water exhibited 70% developing palpable tumors by day 21 compared with 20% of controls. Cd-exposed mice also developed significantly larger and heavier tumors at 6 weeks with p = 0.031, and 0.028 respectively. Transcriptomic profiling identified 158 differentially expressed genes (DEGs). Following false-discovery-rate correction ≤ 0.05 and |log₂ fold-change| > 1, five genes remained significantly altered: CHRNA2, HPGD, GMPR, RFX3 and IVD. GSEA of the xenografts identifies enrichment in cell cycle, mitosis, hypoxia, and inflammatory pathways, with downregulation of mitochondrial respiration and detoxification. These findings suggest Cd exposure induces transcriptional programs associated with prostate cancer progression.

**Conclusion:** Near-physiological Cd exposure promotes aggressive prostate cancer behavior while inducing transcriptomic alterations associated with tumor progression.

**Graphical Abstract:** 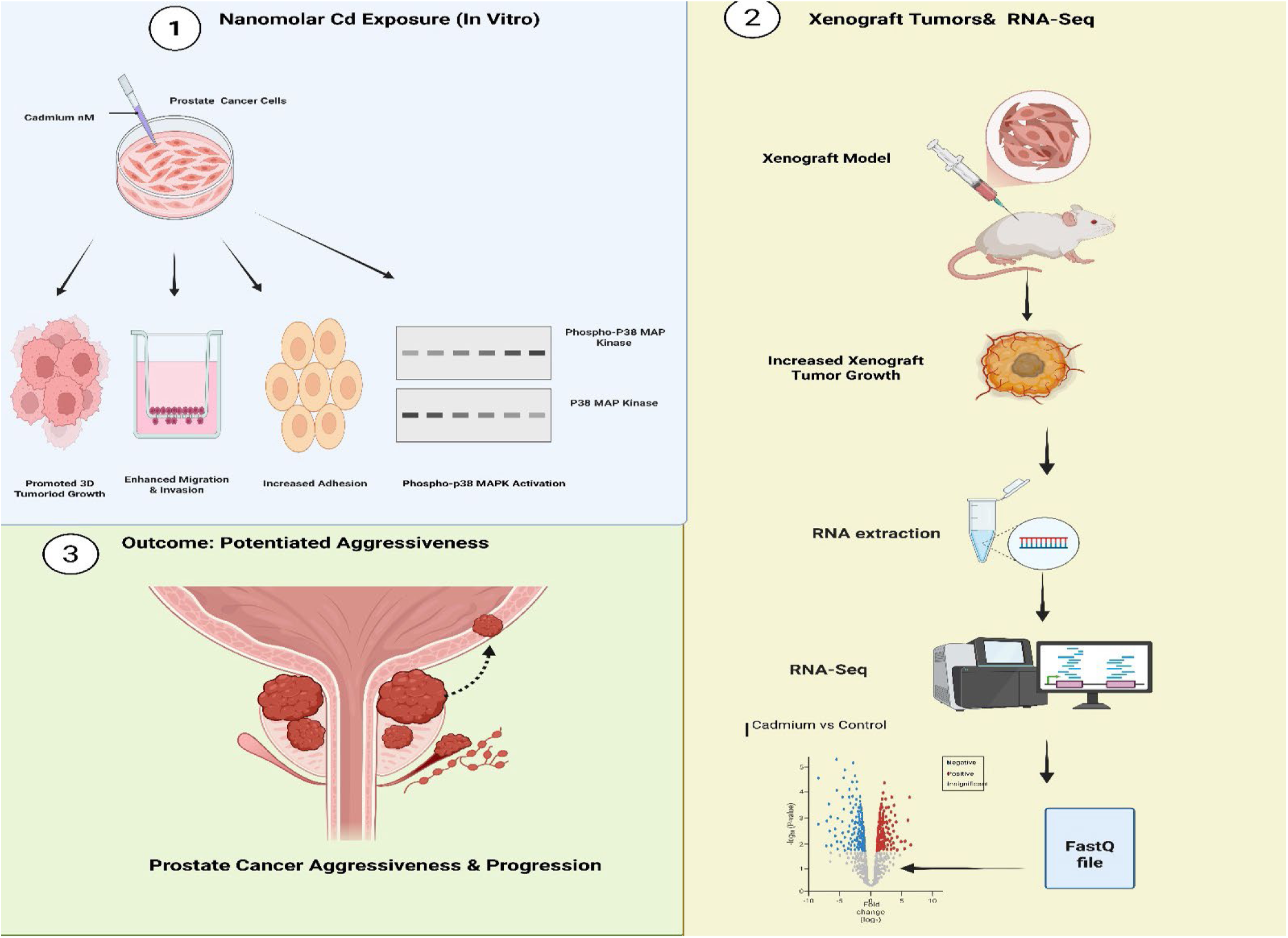

**Created in BioRender. Munirathinam, G. (2026)** https://BioRender.com/d59dzq9

**Highlights:**

- Nanomolar CdCl₂ concentrations enhance 3D growth in RWPE-2 and LAPC-4 cells, and in 2D cultures they increase PC-3 adhesion, migration, and p38 MAPK-mediated invasion
- Cadmium-treated mice develop xenograft tumors earlier, with significantly greater tumor volume and weight at 6 weeks exposure
- RNA-seq identifies five FDR-significant DEGs (CHRNA2, HPGD, GMPR, RFX3, IVD), with transcriptomic separation driven by cadmium status (PC1: 73.1%).
- GSEA of the xenografts identifies enrichment in cell cycle, mitosis, hypoxia, and inflammatory pathways, with downregulation of mitochondrial respiration and detoxification

## 1. Introduction

Cadmium (Cd) is an environmental pollutant with widespread exposure mainly through drinking water [1], ingesting contaminated crops [2], smoking [3], air pollution [4], and occupational exposure [5]. It is a well-recognized lung carcinogen [6–8]. Nevertheless, its role in prostate cancer (PCa) etiology at environmentally relevant levels still lacks definitive evidence. Meta-analyses of epidemiological studies have shown discordant results [9, 10]. However, considerably higher levels of Cd in blood or prostate tissue have been found in some men with PCa.

Here, we examine the hypothesis that, independent of its potential roles in cancer initiation or promotion, Cd may facilitate the progression of an already established PCa malignancy. Deaths from PCa are associated with its progression. While most PCa cases are indolent, it is the second leading cause of death in American men [11, 12]. One out of 44 men diagnosed with PCa will die from PCa [13]. While differences in mutation profiles could explain why only some tumors become aggressive over time, environmental Cd exposure could be one of the factors that cause already established PCa to acquire a more aggressive phenotype. In support of this hypothesis, our previous work demonstrated that individuals with the highest quartile of Cd levels in histologically normal prostate tissue adjacent to cancer have a worse prognosis for recurrence after radical prostatectomy compared to those in the lowest Cd quartile, even after adjustment for race, tumor grade, and stage [14]. Although a similar but smaller study did not come to the same conclusion in smokers vs. nonsmokers, it found a higher Cd to lead ratio in prostate tissue of recurrent PCa cases compared to non-recurrence cases [15].

Various studies of in vitro Cd effects on cancer used micromolar concentrations [16–19], even though normal body fluid levels in the general population rarely exceed 5 nM [20] and can be protein-bound, thus less bioavailable [16]. By comparison, there is substantial literature addressing the effect of much higher, micromolar Cd exposure levels on the initial steps of prostate carcinogenesis, both in cell lines and in experimental animals [17–21]. To approximate physiological conditions, we used in vitro CdCl_2_ concentrations as low as 0.5-10 nM, which corresponds to 0.056 to 1.12 µg/L Cd^2+^ ion levels in body fluids that surround prostate cancer cells in vivo. We used nanomolar concentrations of Cd to examine its effects on the growth, invasion, migration, and adhesion of PCa cells in vitro. Previous research has demonstrated that Cd enhances in vitro migration and invasion, but these studies were limited using extremely high Cd concentrations [22, 23]. Additionally, we used a mouse xenograft model to investigate whether exposure to environmental Cd levels in drinking water increased PCa xenograft growth. This was followed by RNA sequencing to examine differential gene expressions in those xenografts, comparing mice exposed to Cd in their drinking water with the control groups. To our knowledge, no studies have addressed whether Cd exposure at near-normal concentrations influences the aggressiveness of established prostate cancer cells.

## 2. Materials and methods

### 2.1. Cell culture

Androgen-insensitive PC-3 cells and tumorigenic RWPE-2 prostate epithelial cells were obtained from American Type Tissue Culture Collection (ATCC) (Manassas, VA). The LAPC-4 cell line, which expresses wild-type androgen receptors, was kindly provided by Dr. D. Vander Griend at the University of Illinois Chicago (UIC).

Cells were cultured in RPMI medium (Gibco, Grand Island, NY), supplemented with 10% Fetal Bovine Serum (Gemini Bio, Sacramento, CA) and 1% penicillin/streptomycin (Gibco, Grand Island, NY). LAPC-4 cells were cultured in IMDM medium (Gibco, Grand Island, NY), supplemented with R1881 (Sigma, St. Louis, MO), 10% FBS, and 1% penicillin/streptomycin. Finally, RWPE-2 cells were cultured in keratinocyte medium (Gibco, Grand Island, NY). Cells were maintained in a humidified incubator at 37°C and 5% CO_2_. All cells were authenticated by ATCC using short tandem repeat (STR) profiling.

### 2.2. 3D-growth assays

A 50 µl base layer of 1:1 Matrigel® (Corning, New York, NY) was added to each well of a 96-well plate and incubated at 37°C with 5% CO_2_ for 30 minutes to solidify. Cells were counted and suspended in 50 µL of media, combined with 50 µL of Matrigel, and added to the basal layer. The plate was then incubated for 30 minutes at 37°C and 5% CO_2_. CdCl_2_ was added on top of the seeded cells at 10, 25, and 50 nM for LAPC-4 cells, 100 nM for RWPE-2, and 10 nM for PC-3 cells, incubated at 37°C, 5% CO_2_ until imaging at 30 days (RWPE-2), 10 days (PC-3), or 16 days (LAPC-4). Culture medium and CdCl_2_ were replaced every three days. An EVOS FL Auto microscope (Thermo Fisher, Waltham, MA) was used for spheroid imaging. Areas of spheroids were measured using ImageJ software.

### 2.3. Adhesion assays

PC-3 cells were labeled with (1 µCi/mL) ^3^H-thymidine overnight, washed, and treated with varying concentrations of CdCl_2_ for 6 hours. The cells were then plated on flat-bottomed 96-well polystyrene tissue culture plates (Corning Costar, Cambridge, MA) coated with Matrigel®. One hundred microliters of cell suspension (8 × 10^5^ cells/mL) were added to each well and incubated for 5, 10, 15, 30, 60, or 90 minutes at 37°C. Subsequently, the plates were gently rinsed once with serum-free medium to remove non-adherent cells. Cells that were attached to the coated plates were then dissociated with trypsin-EDTA, followed by the addition of 3 mL of scintillation fluid to each vial and quantitation of the radioactivity using a scintillation counter (Packard, Downers Grove, IL). The percentage of adherent cells in each well was calculated using the total count controls (100 μL of initial cell suspension).

### 2.4. Transwell^®^ invasion and migration assays

Cells were labeled with ^3^H-thymidine overnight, rinsed to remove unincorporated label, and then treated with CdCl_2_ for 6 hours, as described in Section 2. 3.. They were washed three times and then allowed to penetrate a Transwell filter (Costar, Cambridge, MA) coated with a reconstituted basement membrane layer (Matrigel) for 48 hours without any chemotactic gradient. The percentage of cells passing through the membrane was quantified by calculating the cell-associated counts per minute (cpm) in the lower chamber as a percentage of the total cell-associated cpm added to each well. The motility assay is a modified version of the Transwell invasion assay, in which only a very light priming coat of Matrigel (1:100 dilution, 20 µL per insert) was applied to the filter surface.

### 2.5. Western blot

To preserve the phosphorylated form of p38 MAP kinase, cell protein extracts were obtained with protease inhibitors aprotinin, leupeptin (Boehringer-Mannheim, Indianapolis, IN), Phenylmethanesulfonyl fluoride (PMSF, Life Technologies) and dithiothreitol (DTT) (Fisher Scientific, Pittsburgh, PA), as well as the phosphatase inhibitor sodium orthovanadate (Sigma Chemical Co., St. Louis, MO). Briefly, the procedure involved Sodium Dodecyl Sulfate-Polyacrylamide Gel Electrophoresis (SDS-PAGE) of the heat-denatured protein extracts followed by electrotransfer to polyvinylidene fluoride (PVDF) membranes (Micron Separations, Inc., Westboro, MA). Following a blocking step with non-fat dry milk, the membranes were incubated with primary antibodies to phospho-p38 MAP kinase (Thr180/Tyr 182) at 1:1000, total p38 MAP kinase at 1:1000 (New England Biolabs, Beverly, MA), and β-glyceraldehyde-3-phosphate dehydrogenase (GAPDH) at 1:2000 (East Acres Biologicals, Southbridge, MA). The blots were washed and incubated with the secondary antibody horseradish peroxidase (HRP)-labeled anti-rabbit IgG (New England Biolabs, Beverly, MA) at a 1:2000 dilution. The blots were again washed and then developed with the New England Biolabs Phototope®-HRP Western Detection kit according to the manufacturer’s recommendations. They were then sealed in plastic and exposed to Kodak XAR film. The band density images were analyzed using a Multi-Image Light Cabinet Densitometer (Alpha Innotech Corporation, San Leandro, CA).

### 2.6. Animal studies

Animal studies were conducted in Association for Assessment and Accreditation of Laboratory Animal Care (AAALAC)-accredited facilities at UIC, with approval from the Institutional Animal Care and Use Committee (IACUC). Male athymic nude mice (Foxn1^nu^) were obtained from The Jackson Laboratory (Bar Harbor, ME). All animals were ad libitum fed a low Cd content diet (0.05 mg/kg diet Cd (certified natural ingredient diet 5002, LabDiet, St. Louis, MO)) and provided ad libitum with acidified water containing 0 ppm (control), or 20 ppm (20 mg/L) CdCl_2_. After 9 weeks of CdCl_2_ exposure, mice were injected with 1 × 10^6^ LAPC-4 cells suspended in 250 μL of full-serum IMDM medium supplemented with 1 nM R1881, followed by 250 μL of Matrigel (Corning, MA) injected into each flank. The injection site was sealed with 3M Vetbond (Animal Care Products, St. Paul, MN). Prior to cell injections, mice were anesthetized with an intraperitoneal injection of 100 mg/kg ketamine and 10 mg/kg xylazine to facilitate injection. Six weeks after the injection, the animals were euthanized, and the tumors were removed. The tumors were stored at −80°C for further studies, and their weights were recorded.

### 2.7. RNA-seq analysis and sample annotation

RNA was extracted from tumor tissues using TRIzol reagent (Life Technologies, Gaithersburg, MD) and the RNeasy Extraction Kit (QIAGEN, Germantown, MD). Following the extraction, the RNA samples were submitted to Novogene Ltd. (Davis, CA) for RNA sequencing. RNA-seq data were generated using various tools, including STAR, HTSeq, Cufflinks, and Novogene wrapped scripts. Read alignments were performed with TopHat. Reference genome and gene annotation files were obtained from NCBI, UCSC, or Ensembl genome browsers. STAR built reference genome indices. STAR (v2.5) aligned paired-end clean reads to the reference genome. Samples were categorized into two groups beforehand: Control (A1, A2, A3, A5; n=4) and Cd 20 ppm (A7, A9, A10; n=3). Only protein-coding genes were kept for further analysis.

### 2.8. Differential expression analysis

Differential expression analysis was performed in R (version 4.5.2) using DESeq2 (v1.48.1). Genes with a total count of at least 10 across all samples were retained, yielding 15,309 genes for analysis, following the standard DESeq2 workflow. Log2 fold-change estimates were refined using the apeglm shrinkage method to improve effect-size accuracy in our small-sample setting (n = 7). Wald tests compared Cd at 20 ppm to the control, producing log2 fold changes and p-values, which were adjusted for multiple testing using the Benjamini–Hochberg method (FDR). For initial differentially expressed gene (DEG) detection, genes were considered differentially expressed if they had an unadjusted p-value ≤ 0.05 and |log2 fold change| > 1 (>2 fold-change). An additional, more stringent false discovery rate (FDR) (padj) threshold of ≤ 0.05 was set, using the same fold-change cutoff. Counts were transformed using a variance stabilizing transformation (VST, blind=TRUE) for visualization and sample-level analyses. PCA was performed using plotPCA on the top 500 most variable genes, displaying samples in PC space with colors indicating conditions. Volcano plots showed log2 fold change against −log10(p-value), using established thresholds. MA plots depict log2 fold change versus mean normalized expression (log scale on the x-axis). Heatmaps, generated from VST data restricted to the DEG set, were used with ComplexHeatmap (v2.24.1). Expression values were scaled by gene (using a Z-score across samples), clipped to ±1.5, and hierarchically clustered both by gene and by sample. Column annotations indicated the experimental condition.

### 2.9. Gene set enrichment analysis

Gene set enrichment analysis (GSEA) was conducted using fgsea (version 1.34.2) with gene sets from MSigDB (version 25.1.1). Genes were ranked according to the DESeq2 Wald statistics and tested with fgseaMultilevel, with gene set size constraints (minSize = 15, maxSize = 500). The MSigDB collections examined included Hallmark (H), GO Biological Process (C5: BP), Oncogenic Signatures (C6), Reactome (C2: CP: REACTOME), and KEGG (C2: KEGG-like sets). As orthogonal validation, the competitive gene set test CAMERA (limma package) was applied to the same collections using the variance-stabilized expression matrix, and concordance between GSEA and CAMERA results was assessed. Pathways were considered significant at an FDR (padj) ≤ 0.05. Enrichment plots for the top pathways displayed normalized enrichment score (NES), nominal p-value, and FDR.

### 2.10. Transcription factor activity inference

Transcription factor (TF) activity was estimated using the DoRothEA regulon database (confidence levels A and B) coupled with the VIPER algorithm. The analysis was applied to the variance-stabilized expression matrix. For each TF, activity scores were compared between Cd-treated and control groups using Welch’s t-test, and p-values were adjusted for multiple testing using the Benjamini–Hochberg method. TFs were annotated for known relevance to prostate adenocarcinoma (PRAD) based on established literature.

### 2.11. Statistics

Results are expressed as the mean ± SD. Given the skewed distributions, unequal variances, and presence of outliers in the 3D growth data, group differences were assessed using a permutation test based on the difference in means. This approach does not require assuming normally distributed data and allows the observed difference in means to be evaluated against a permutation-based null distribution, making it appropriate for our data characteristics. Statistical analysis for the invasion, migration and adhesion assays was performed using InStatTM statistical software (GraphPad Software, Inc., San Diego, California). Student’s t-test was used to calculate p-values. Differences were considered significant when p< 0.05. The results of these assays are presented as mean ± standard error of the mean (SEM). Animal xenograft data were analyzed using Fisher’s Exact test, Mann-Whitney test, and permutation tests as appropriate for the outcome analyzed. GraphPad Prism software (La Jolla, CA) was used for these analyses.

Gene-level differential expression was assessed using DESeq2 Wald tests with Benjamini–Hochberg FDR correction across the tested genes. Because this study involves 7 samples (4 controls, 3 Cd) and aims to identify candidate genes for follow-up validation, an exploratory DEG screening employed an unadjusted p-value threshold (p ≤ 0.05) combined with an effect-size criterion (|log2FC| > 1). This approach highlights signals with practical significance while maintaining sensitivity in a small-sample setting. Conversely, pathway-level conclusions relied on FDR-controlled results (fgsea padj ≤ 0.05), explicitly accounting for multiple testing in enrichment analyses across large gene set collections. Significance thresholds were prespecified: exploratory gene-level results used unadjusted *p* ≤ 0.05, and pathway-level significance used FDR ≤ 0.05.

## 3. Results

### 3.1. Cadmium exposure increased PCa spheroid growth in 3D culture

RWPE-2 and LAPC-4 spheroids exposed to near physiological levels of CdCl_2_ (10 - 100 nM) for 16 days (LAPC-4), and 30 days (RWPE-2) displayed increased growth in 3D cultures (Fig. 1A and 1B). This demonstrated the growth-enhancing effects of Cd on two different PCa cell lines, with varying androgen sensitivity, derived from patients (LAPC-4) and one from tumorigenic, immortalized human prostate epithelial cells (RWPE-2).

**Fig. 1.**
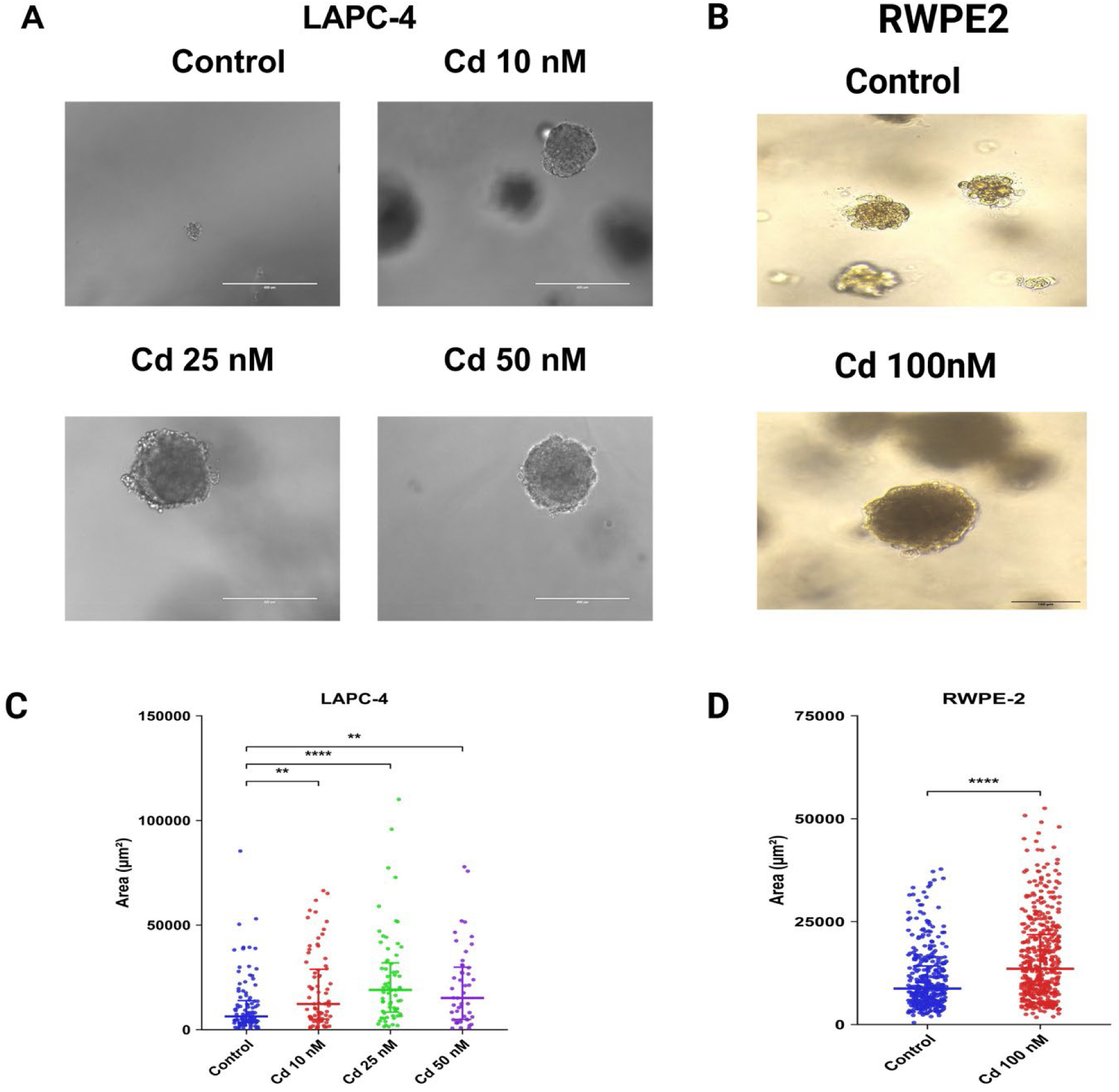
Cd increased growth of prostate cell lines in 3D cultures: **A**) LAPC-4 cells were treated with 10, 25, and 50 nM CdCl_2_ for 16 days. B) RWPE-2 cells were treated with 100 nM CdCl_2_ for 30 days. Representative 3D culture images are displayed at the top, and dot plots are shown at the bottom of each panel. Mann-Whitney tests were used for statistical analysis (* p<0.05; ** p<0.01; *** p<0.001, **** p<0.0001).

### 3.2. Cd pre-exposure increased early adhesion in PC-3 cells 2D cultures

PC-3 cells were pre-exposed to various concentrations of CdCl_2_ for 6 hours, detached, resuspended in medium, and allowed to adhere to a Matrigel®-coated surface. CdCl_2_ resulted in increased cell adhesion of PC-3 cells (Fig. 2). At CdCl_2_ concentrations of 1 and 10 nM, cell adhesion was significantly increased at 5 and 15 minutes; however, the most significant increase in PC-3 cell adhesion occurred at 30 minutes (p < 0.01, Fig. 2). In contrast, Cd pre-treatment did not alter the number of cells that ultimately bound to Matrigel®, as nearly all the cells had adhered after 60 or 90 minutes even in the absence of Cd. Thus, Cd exposure increased PC-3 cell adhesion to the basement membrane material at early time points.

**Fig. 2.**
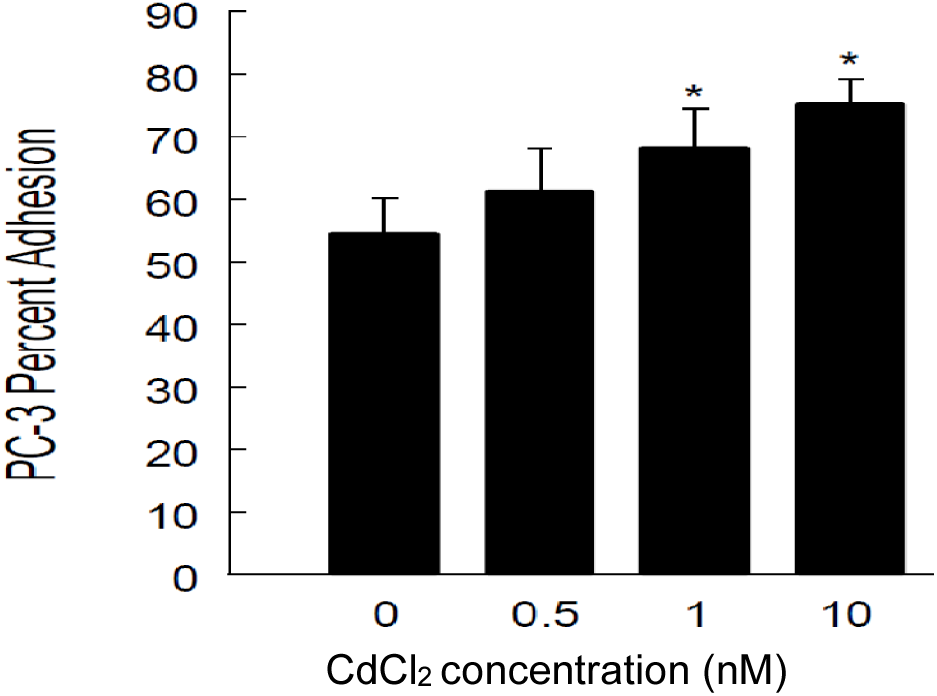
Brief CdCl_2_ exposure affects PC-3 cell adhesion. After pre-exposing PC-3 cells to different CdCl_2_ concentrations for 6 hours, they were allowed to adhere to Matrigel®-coated wells for 30 minutes. Data presented as mean ± SEM from three independent experiments. * p < 0.01 compared to control (0 nM CdCl_2_).

### 3.3. Cd pre-exposure resulted in increased PCa cell invasion and migration

Pre-exposure to 0.5 - 10 nM CdCl_2_ for six hours enhanced the invasion of PC-3 cells through Matrigel® (Fig. 3A). Additionally, CdCl_2_ at a concentration of 10 nM also promoted PC-3 cell migration (Fig. 3B).

**Fig. 3.**
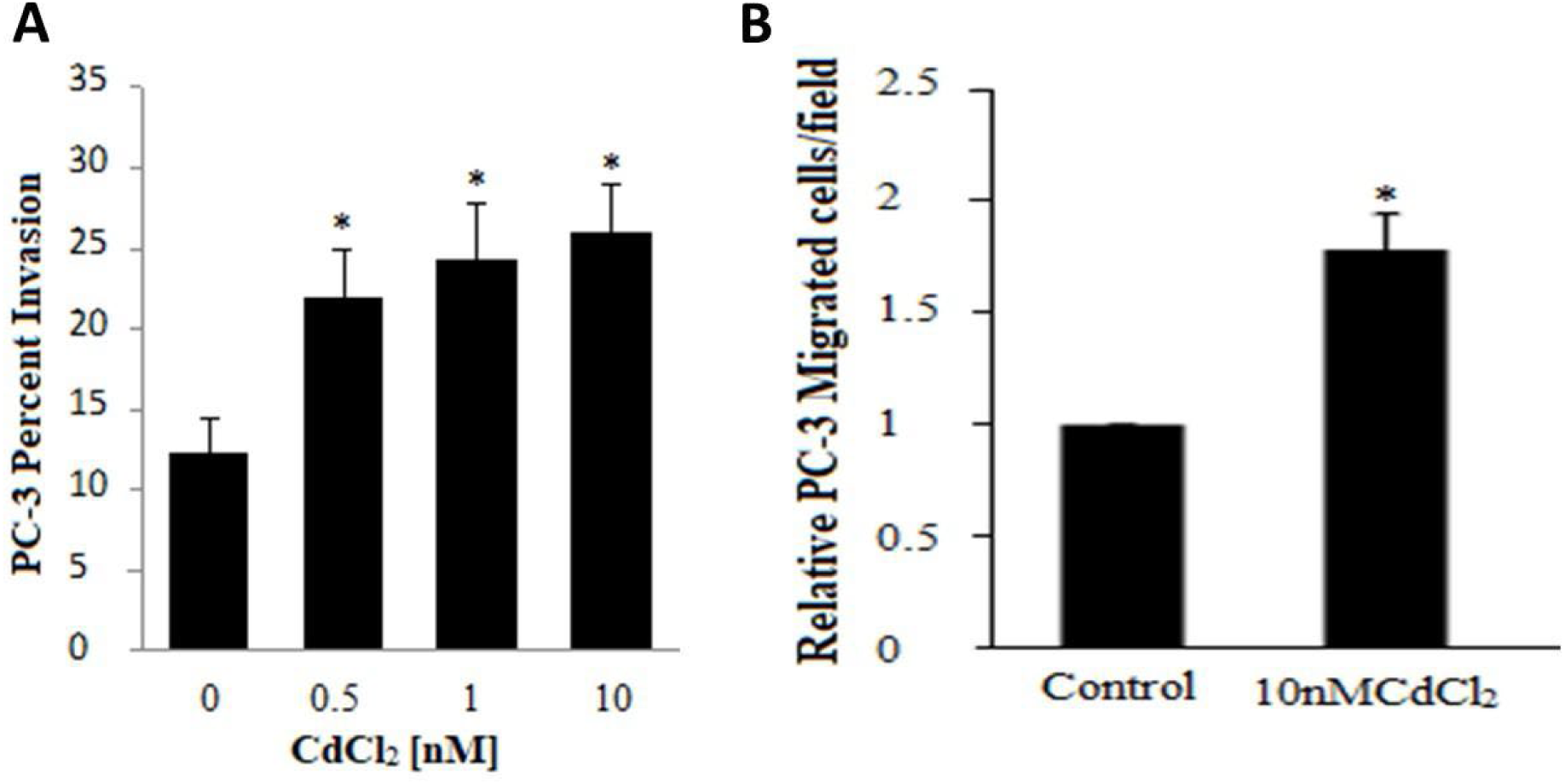
CdCl_2_ pre-exposure increases PCa cell invasion and migration. A) Cells that passed the Matrigel® and the transmembrane were stained and counted. The mean cell numbers are plotted with their standard deviations of four independent experiments. * p value < 0.05. B) Cells that passed through the filter were stained with crystal violet and the number of cells per high power field counted. The cell number is plotted as the mean ± SEM of three independent experiments. * p value < 0.05.

LAPC-4 and RWPE-2 cells do not perform well in invasion and migration assays and were therefore not studied.

### 3.4. Cd stimulates p38 MAP kinase activation

Previous reports have indicated that high Cd concentrations activate p38 MAP kinase and increase invasiveness [32]. We investigated whether CdCl_2_ could also induce increased PC-3 cell invasion at the low Cd concentration via p38 MAP kinase-mediated mechanism. Exposure of PC-3 cells to CdCl_2_ resulted in an increase in phospho-p38 MAP kinase levels within 45 minutes, with the highest elevation above control noted 2 hours following CdCl_2_ treatment (Fig. 4A). Incubation of PC-3 cells with CdCl_2_ did not result in a significant change in total p38 levels during 7 hours of exposure. Thus, in PC-3 PCa cells, treatment with CdCl_2_ led to an early increase in levels of phosphorylated p38 MAP kinase protein. Cadmium also increased cell invasiveness (Fig. 4B).

**Fig. 4.**
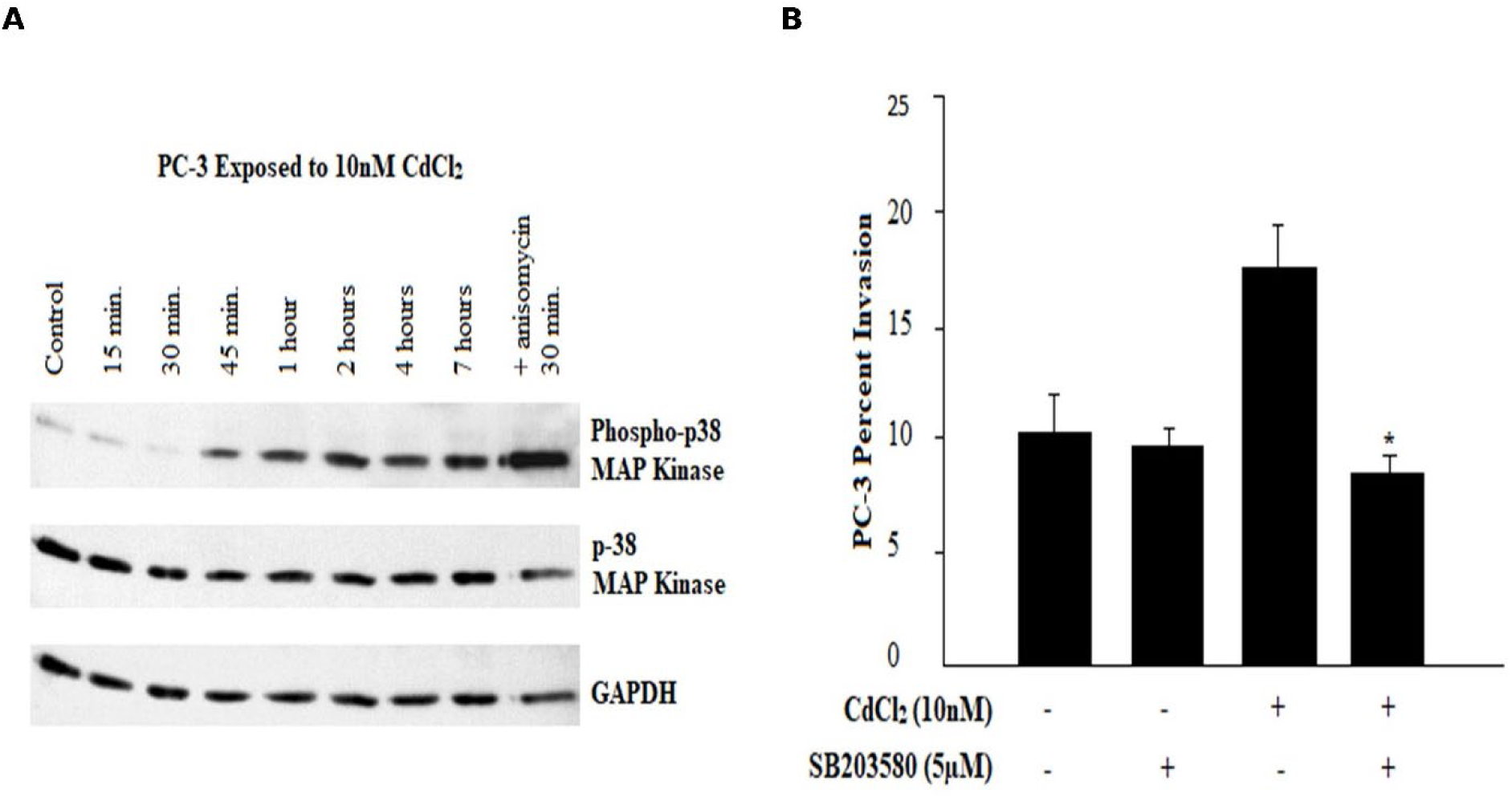
Cd effect on invasion is partially mediated by p38 MAP kinase in PC-3 cells. A) Western blot indicating phospho-p38 levels in response to 10 nM CdCl₂ over time. B) Invasion of PC-3 cells following p38 inhibition by SB203580. Data are presented as mean ± SEM from three independent experiments. * Indicates p value <0.05 when comparing CdCl₂ with and without the p38 MAPK inhibitor.

### 3.5. Cadmium exposure promotes LAPC-4 xenograft growth

To assess the effect of Cd on PCa xenografts growth, we divided nude mice into two groups: a control group receiving drinking water and a Cd-exposed group receiving drinking water supplemented with 20 ppm CdCl₂ for 9 weeks. Following subcutaneous inoculation of 1 × 10⁶ LAPC-4 cells into each flank, mice continued to receive Cd for 6 weeks, to assess its effects on xenograft growth.

At the conclusion of the study, mice were euthanized and xenograft tumors were excised, weighed, and processed for downstream analyses.

In control animals, the first two tumors appeared by day 21 after cell inoculation. In contrast, by day 21, 70% of injection sites in Cd-exposed group had developed palpable and measurable tumors, indicating an accelerated time-to-tumor-appearance following Cd exposure (Table 1). A statistically significant difference in tumor size and weight between the two groups became apparent at 6 weeks when the experiment was terminated (Table 1). Comparable studies were not performed with RWPE-2 cells because these cells require months to form tumors in nude mice and grow 5-fold slower than LAPC-4 cells.

**Table 1.**
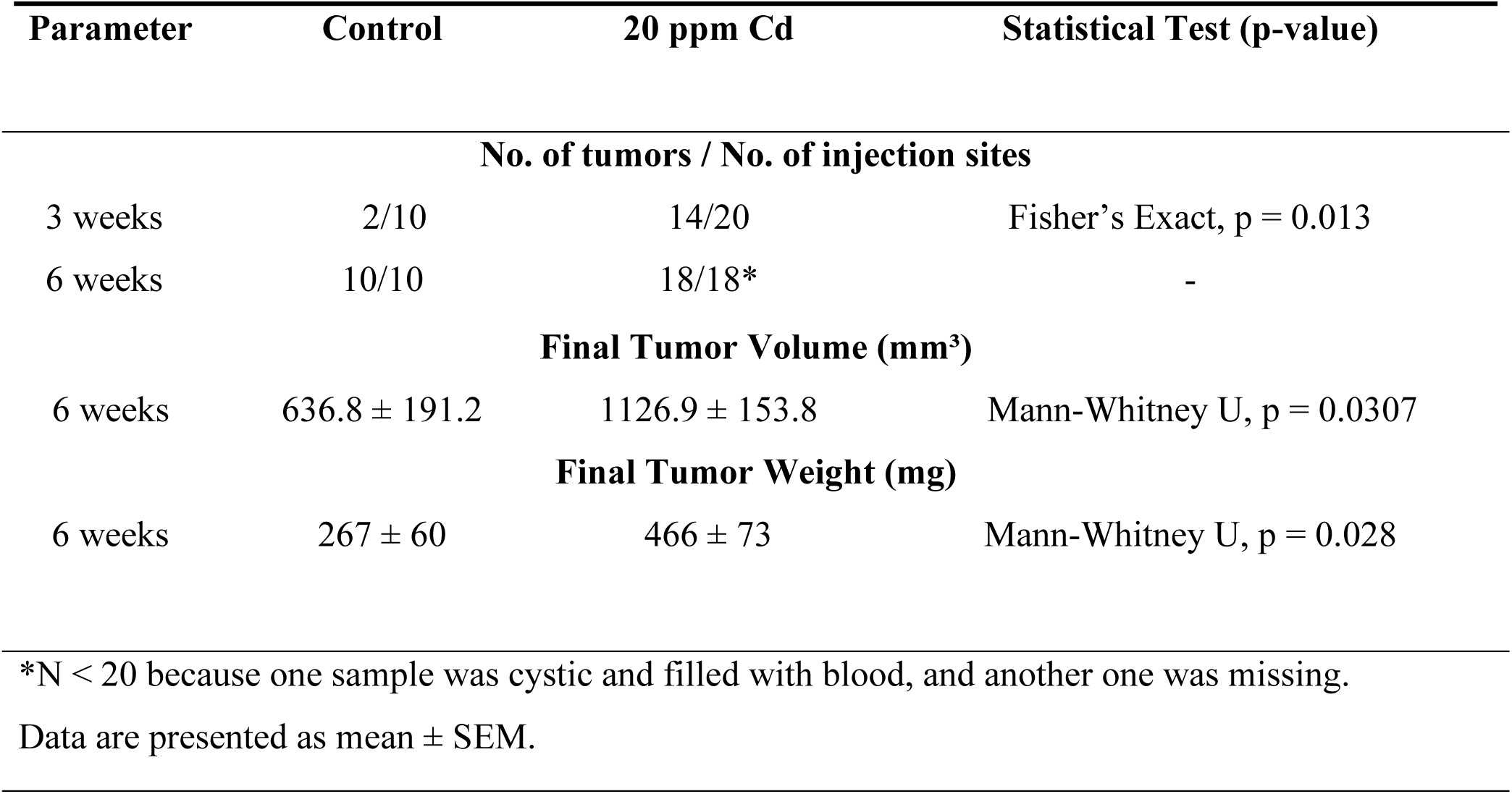
Effect of Cd in the drinking water on subcutaneous growth of LAPC-4 human PCa cells in nude mice.

### 3.6. Transcriptomic response of PCa xenografts to Cd exposure

RNA-seq was performed and analyzed as described previously in the methods section. Principal component analysis (PCA) was conducted to examine variability in the expression profiles. As shown by our study, the samples are mainly separated by Cd status. PC1 explained 73.1% of the total variance, and PC2 explained 14.0%, indicating that Cd exposure is the primary factor influencing transcriptomic differences in our samples. Except for Cd sample A7, which showed a slightly intermediate position relative to A9/A10—consistent with biological variability, there remains a clear separation at the group level (Fig. S1).

### 3.7. Impact of Cd exposure on differentially expressed genes

Differential expression analysis using DESeq2 identified five genes that remained significant after FDR correction (padj ≤ 0.05, |log2FC| > 1; Table 2). These include the downregulated CHRNA2, HPGD, and GMPR, and the upregulated RFX3 and IVD. Downregulation of CHRNA2 suggests disrupted cholinergic signaling involved in prostate epithelial differentiation. Reduced HPGD expression implies impaired prostaglandin catabolism, potentially promoting pro-inflammatory tumor-supporting prostanoid signaling. Among upregulated genes, RFX3 participates in ciliogenesis and developmental signaling, while IVD participates in branched-chain amino acid metabolism, possibly reflecting enhanced biosynthetic activity.

**Table 2.**
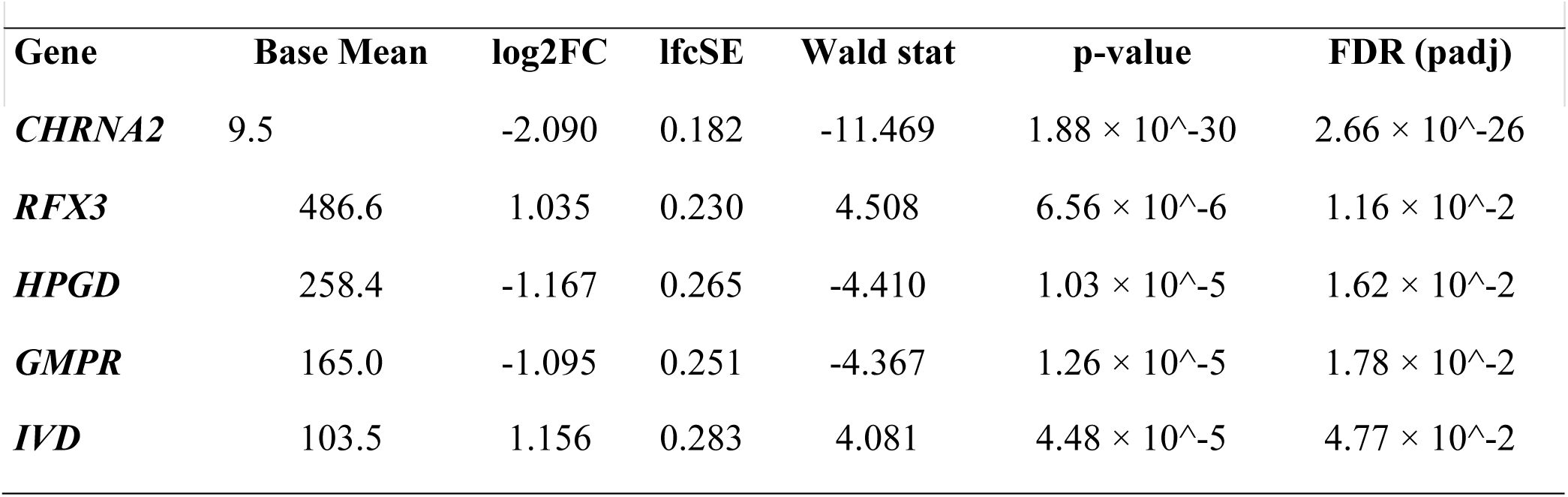
Top 5 genes ranked by smallest FDR (padj ≤0.05, |log2FC| > 1)

| **Gene** | **Base Mean** | **log2FC** | **lfcSE** | **Wald stat** | **p-value** | **FDR (padj)** |
|---|---|---|---|---|---|---|
| ***CHRNA2*** | 9.5 | -2.090 | 0.182 | -11.469 | 1.88 × 10^-30 | 2.66 × 10^-26 |
| ***RFX3*** | 486.6 | 1.035 | 0.230 | 4.508 | 6.56 × 10^-6 | 1.16 × 10^-2 |
| ***HPGD*** | 258.4 | -1.167 | 0.265 | -4.410 | 1.03 × 10^-5 | 1.62 × 10^-2 |
| ***GMPR*** | 165.0 | -1.095 | 0.251 | -4.367 | 1.26 × 10^-5 | 1.78 × 10^-2 |
| ***IVD*** | 103.5 | 1.156 | 0.283 | 4.081 | 4.48 × 10^-5 | 4.77 × 10^-2 |

Using exploratory thresholds (unadjusted p ≤ 0.05, |log2FC| > 1), 158 DEGs were identified (95 upregulated, 63 downregulated; Table S1), including biologically relevant candidates such as the adhesion molecule CD44, the immediate-early gene FOS, and the pro-inflammatory chemokine CXCL8. While these nominal DEGs did not survive multiple testing correction, they clustered into biologically coherent pathways (Section 3.8), supporting their use as an exploratory gene set.

The volcano plot (Fig. 5) distinguishes FDR-significant genes from nominal DEGs, and hierarchical clustering of variance-stabilized expression data for the 158 DEGs confirms that samples group primarily by Cd treatment status (Fig. 6), indicating a cohesive transcriptional response.

**Fig. 5.**
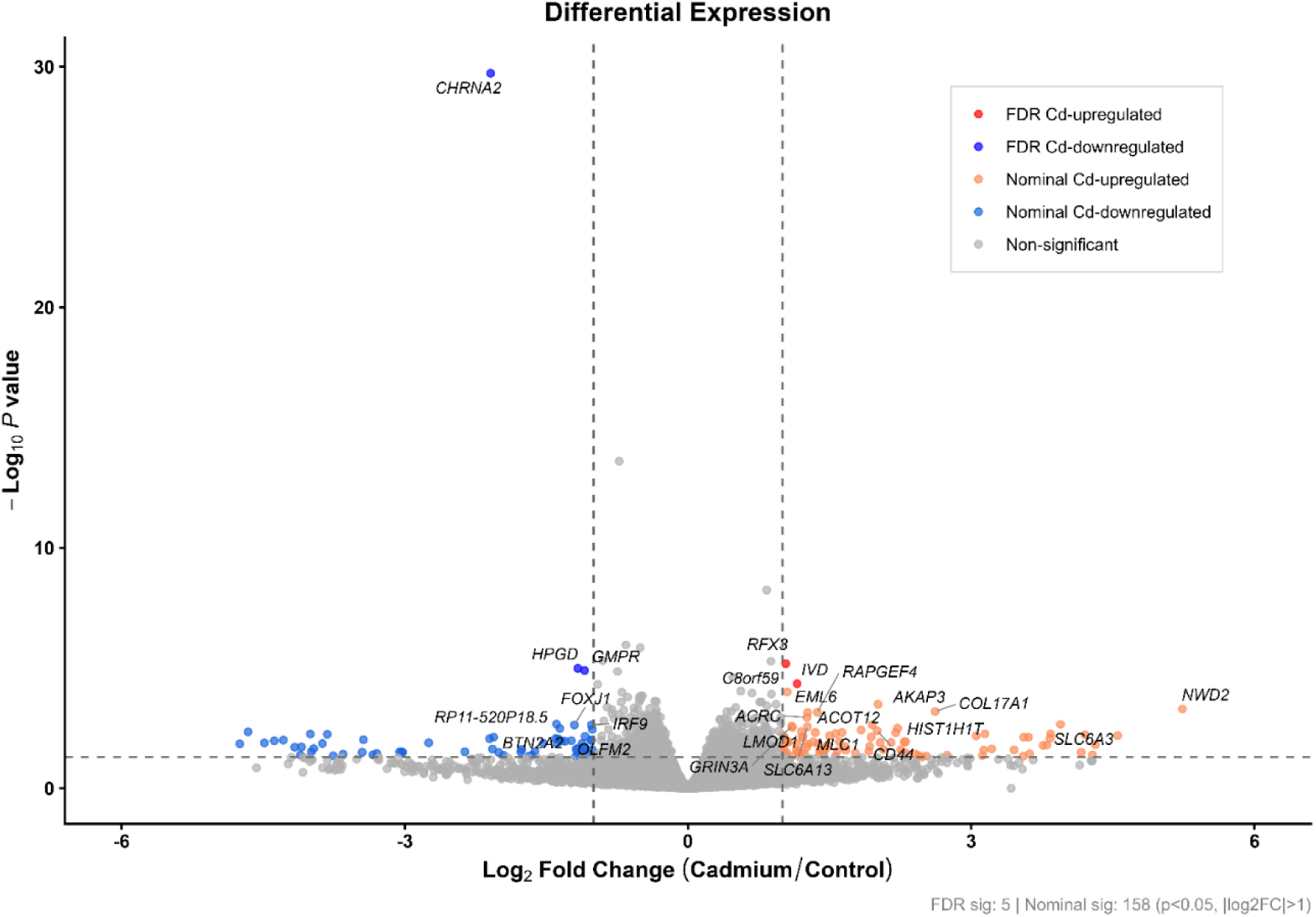
Volcano plot illustrates differential gene expressions in the Cd 20 ppm group compared to the control. The x-axis indicates log2 fold change, and the y-axis shows −log10 P value. Dashed lines mark the thresholds at |log_2_FC| = 1 and P = 0.05. Genes with FDR significance are highlighted in red (upregulated) and dark blue (downregulated), whereas nominally significant genes are shown in orange and light blue. Non-significant genes are gray. Some genes are labeled for reference. In total, 5 genes are FDR-significant, and 158 genes meet the nominal significance threshold.

**Fig. 6.**
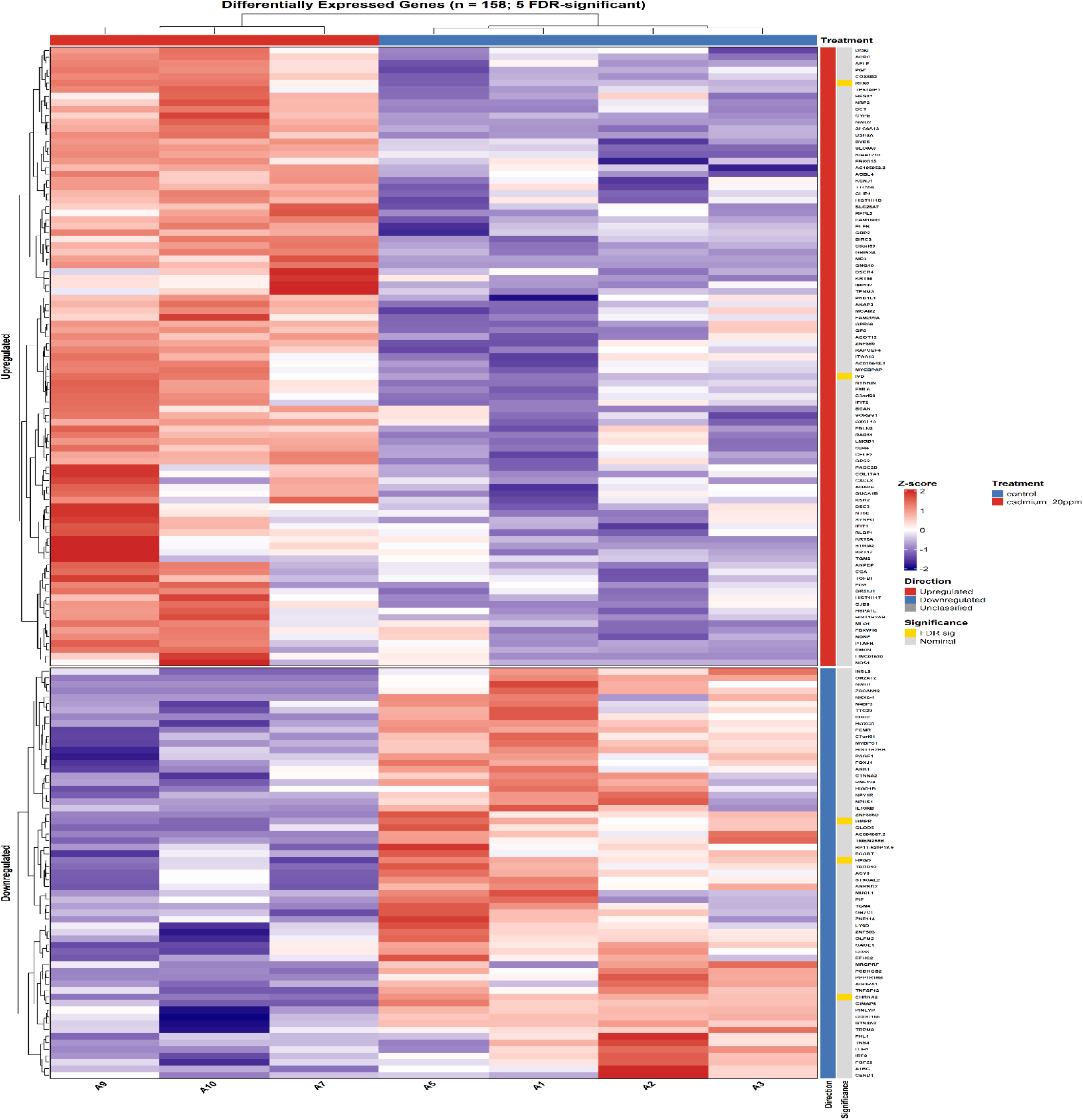
Analysis of DEGs in response to Cd exposure. Heatmap showing 158 genes differentially expressed in the Cd 20 ppm group compared with the control, with P ≤ 0.05 and |log2FC| > 1. Rows denote genes and columns indicate individual samples. Cell colors represent row-scaled Z-scores of normalized gene expressions. Hierarchical clustering was performed on both genes and samples, with the top annotation indicating whether each sample was from the control or the Cd 20 ppm group.

### 3.8. GSEA reveals coordinated pathway changes in proliferation and stress responses

Our results suggest that Cd exposure is associated with a transcriptomic shift toward proliferation and stress signaling, alongside reduced mitochondrial respiration and antioxidant buffering capacity. Notably, xenograft tumors may exhibit coordinated pathway-level alterations even when relatively few individual genes reach significance after multiple testing correction. To examine this, GSEA was performed using a ranked gene list based on the DESeq2 Wald statistic, incorporating all 15,309 tested genes. Significant pathway enrichment (FDR ≤ 0.05) was observed across multiple gene set collections, including Hallmark (24), GO:BP (94), C6 oncogenic signatures (31), KEGG (24), and Reactome (69).

Across these collections, Cd-exposed xenografts showed a consistent pathway-level shift toward proliferative and stress-adaptive programs, reflected by positive normalized enrichment scores (NES). Positively enriched pathways were dominated by cell-cycle progression, mitotic processes, hypoxia, and inflammatory signaling, including the Hallmark Hypoxia and TNFα signaling via NF-κB pathways. In contrast, negatively enriched pathways, which were relatively enriched in control xenografts, were predominantly associated with mitochondrial respiration, electron transport, ATP synthesis, xenobiotic and glutathione metabolism, antioxidant defense, ribosome/translation-related processes, and broader metabolic homeostasis. Notably, KEGG enrichment patterns were weighted toward negatively enriched pathways, indicating that suppression of mitochondrial and metabolic programs was particularly prominent in this collection. Representative enrichment plots for Hallmark, KEGG, GO:BP, and C6 gene sets are shown in Supplementary Figures S2–S5.

To provide additional insight into gene-set analysis, we used CAMERA on the same datasets. CAMERA found 8 significant Hallmark pathways at FDR ≤ 0.05, while no KEGG or GO:BP pathways reached this level. Although the specific pathways identified differed between methods—due to their distinct statistical approaches (self-contained versus competitive testing), the 8 pathways confirmed by CAMERA showed GSEA enrichment scores in the same direction. They also shared common biological themes of proliferative signaling and metabolic suppression (Fig. 7). Enrichment plots for these 8 CAMERA-confirmed Hallmark pathways are provided in Figure S6. Although no KEGG pathways reached CAMERA significance at FDR ≤ 0.05, 7 GSEA-significant KEGG pathways showed directional agreement with CAMERA, further supporting the suppression of mitochondrial and metabolic programs (Fig. S7). This consistent directional agreement across different FDR thresholds supports the conclusion that Cd exposure triggers true pathway-level transcriptional reprogramming.

**Fig. 7.**
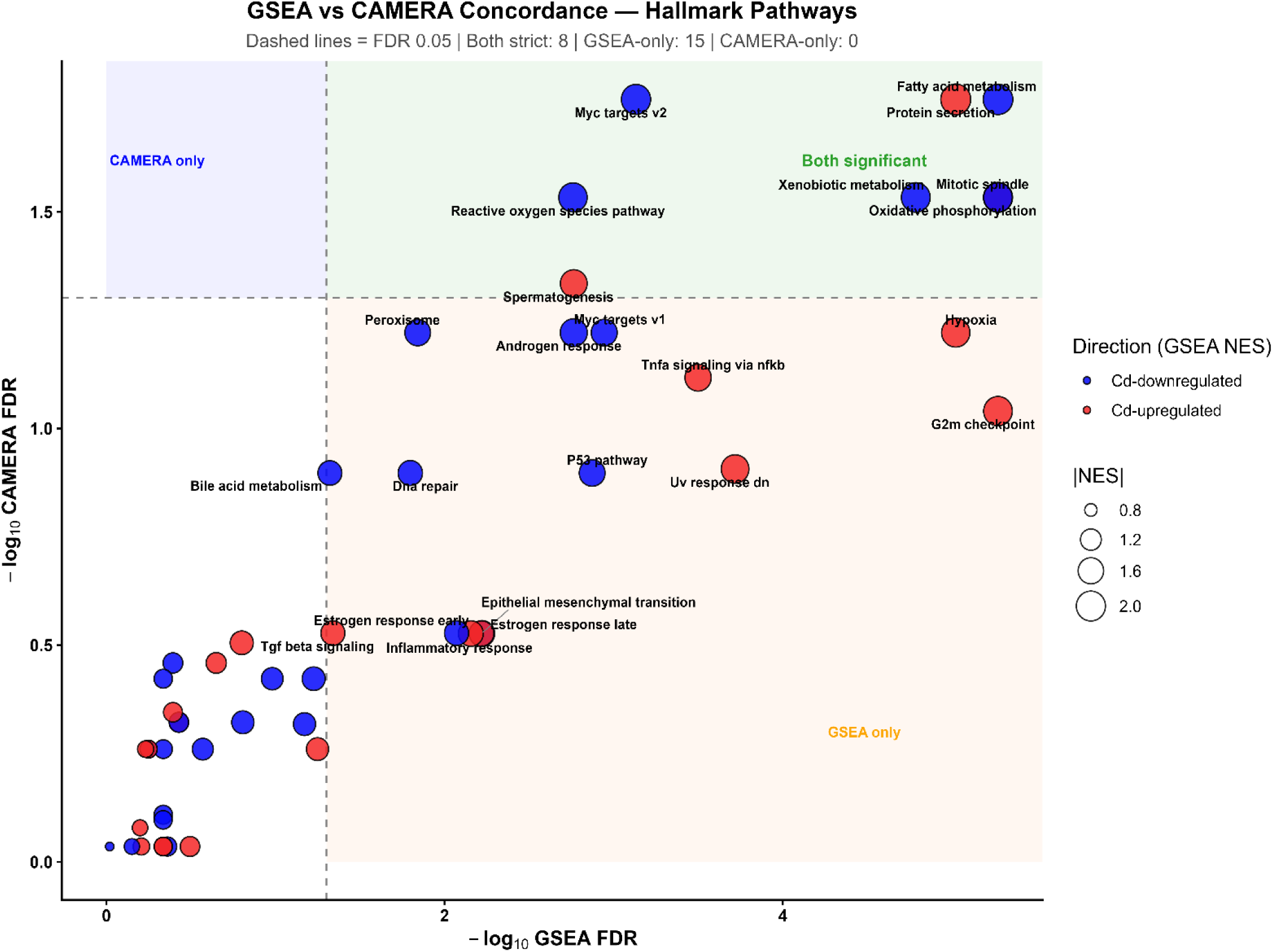
GSEA–CAMERA concordance for Hallmark pathway enrichment. The plot displays −log10(FDR) values from GSEA on the x-axis and CAMERA on the y-axis for Hallmark gene sets in Cd 20 ppm compared to control samples. Dashed lines mark the FDR = 0.05 cutoff. Each point represents a Hallmark pathway, with color indicating enrichment direction (red for upregulated in Cd, blue for downregulated) and size proportional to |NES|. Shaded areas show pathways that are significant by GSEA, CAMERA, or both. Eight pathways reached significance with both GSEA and CAMERA, whereas 15 were significant only by GSEA and none were significant only by CAMERA.

### 3.9. Transcription factor activity analysis reveals Cd-induced regulatory changes

DoRothEA/VIPER-based inference identified nominally altered TF activity in Cd-treated xenografts. Of 118 TFs tested, 7 differed at p < 0.05, but none remained significant after FDR correction (Fig. 8). TFs with higher inferred activity in Cd-treated tumors included E2F1, FOSL2, PPARA, IRF1, and POU2F2, whereas NFE2L2 and CTCF showed higher inferred activity in controls. No prostate cancer–annotated TF met the p < 0.1 threshold. These results therefore provide supportive, hypothesis-generating evidence that Cd exposure perturbs upstream regulatory programs linked to proliferation, stress responses, and metabolic remodeling, in agreement with the pathway-level enrichment analyses.

**Fig. 8.**
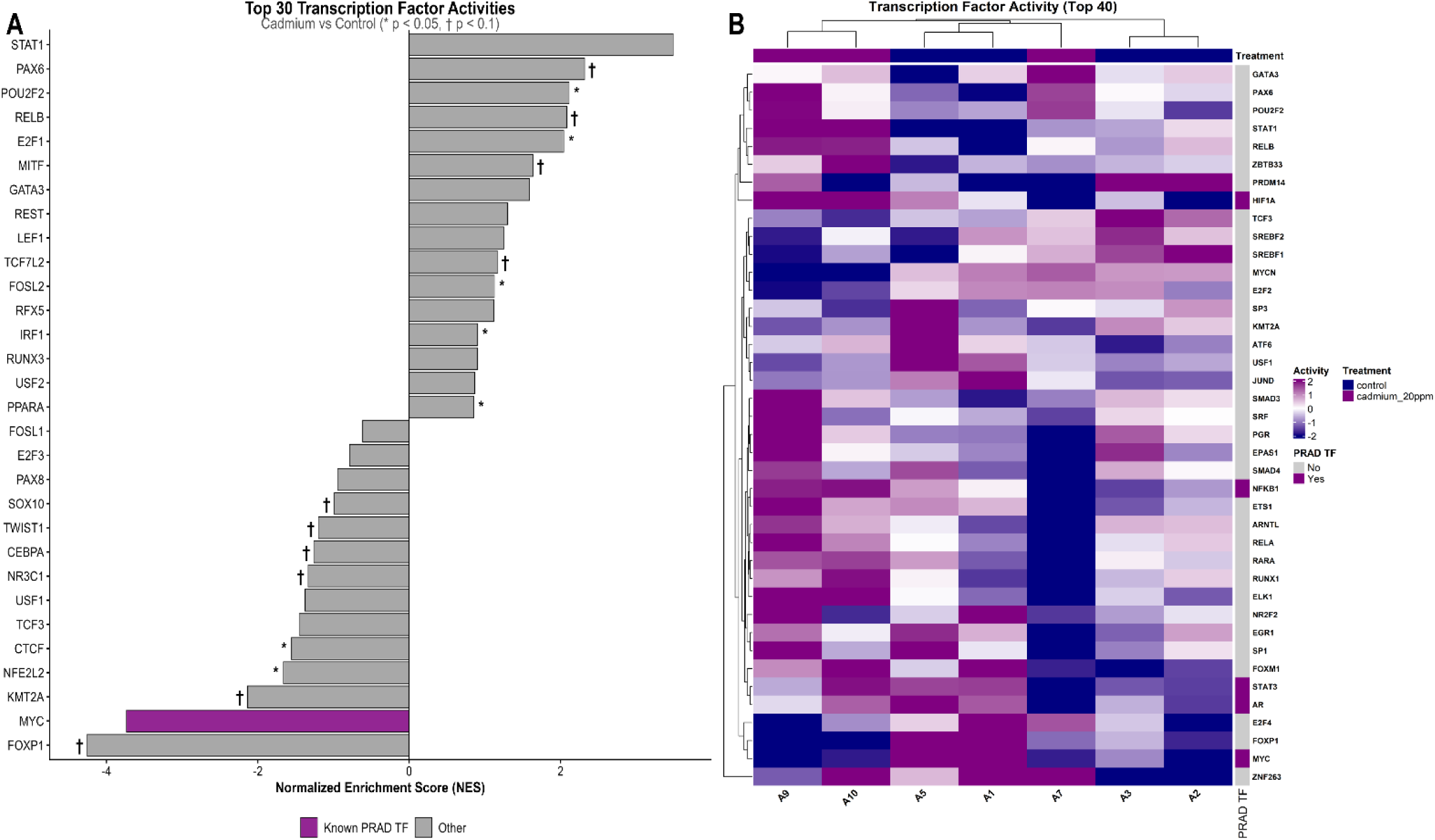
Transcription factor activity changes in Cd-exposed versus control xenografts. TF activities were estimated using the DoRothEA regulon database (confidence levels A and B) and the VIPER algorithm applied to variance-stabilized gene expression data. The bar plot shows the top 30 TFs ranked by statistical significance, with normalized enrichment scores (NES) for the Cd-treated and control groups. Positive values signify higher activity in Cd-treated xenografts, while negative values indicate higher activity in controls. Known prostate cancer–related TFs are highlighted in purple where applicable. Significance levels are marked with * for p < 0.05; † for p < 0.1 (Welch’s t-test).

## 4. Discussion

### 4.1. Cadmium in prostate cancer progression

Our results provide mechanistic and biological support for the plausibility of cadmium as a driver of prostate cancer aggressiveness. To address this question, we combined in vitro, in vivo, and transcriptomic analyses to evaluate the role of Cd in PCa progression.

While Cd is classified by the International Agency for Research on Cancer (IARC) as a Group 1 carcinogen for lung cancer, its association with prostate cancer remains uncertain and requires additional experimental validation.

To the best of our knowledge, we are the first to show that Cd promotes aggressiveness on cell lines that represent earlier PCa stages. Previous studies have largely employed micromolar Cd concentrations that exceed physiologically relevant levels and have primarily focused on cellular transformation rather than tumor progression, a clinically relevant aspect of PCa given its typically indolent nature [24, 25].

Previous prostate xenograft research in the Cd field has mainly relied on benign prostate-derived epithelial models permanently transformed by Cd, rather than on spontaneous human PCa cell lines. For instance, the RWPE-1/CTPE model was developed through chronic exposure to approximately 10 μM Cd for approximately 8 weeks, resulting in tumorigenic cells that formed invasive adenocarcinomas in mice. Additionally, a subsequent study exposed BPH1 cells to 10 μM Cd for an extended period and demonstrated that these cells could form xenografts. These findings suggest that Cd can induce malignant transformation and tumor formation in benign prostate cells, but they do not examine the effects of Cd on xenografts derived from an established spontaneous human PCa line [24, 26, 27]. To the best of our knowledge, our in vivo data shows the effect of Cd on tumor progression for the first time using an established prostate cancer cell model.

Our in vitro mechanistic studies revealed that phospho-p38 MAPK is selectively upregulated, while total p38 protein levels remain unchanged, indicating activation via post-translational modifications rather than increased gene expression. Cd influences p38 MAPK activity rather than expression levels. The p38 MAPK pathway acts as a stress sensor, responding to environmental stress and cytokines, which are important factors in Cd toxicity [29]. Deregulation of p38 MAPK links to advanced tumor stages and decreased survival in prostate, breast, bladder, liver, and lung cancers [16]. In PCa, p38 supports migration and invasion via enhancing matrix metalloproteinases (MMP) expression [30, 31]. Cd activates p38 MAPK through various mechanisms: directly interacting with calcium channels to trigger downstream signaling, increasing ROS levels to activate p38 via ASK1, and disrupting intracellular calcium balance [16]. Our data suggest that p38 is a key node through which Cd exposure may worsen these aggressive traits. Similar effects were seen in gastric cells exposed to Cd, with phospho-p38 rising without changes in total p38 [32]. The p38 inhibitor SB203580 blocked Cd-induced Matrigel invasion, confirming a direct link between p38 activation and Cd-induced invasion. Huang and colleagues demonstrated that p38 MAPK is essential for TGF-β to activate MMP-2 and promote invasion in PC-3 cells [33]. Additionally, p38 contributes to the invasion and migration of DU145 cells by increasing MMP-2, MMP-9, and urokinase-type plasminogen activator [30]. These established roles of p38 in PCa invasion and metastasis support our findings that p38 inhibition prevents Cd-induced invasive behavior.

Furthermore, our transcriptomic data indicate that Cd exposure leads to extensive reprogramming of pathways related to stress, inflammation, and phenotypic flexibility. We observed enrichment in TGF-β signaling, EMT, inflammatory responses, hypoxia, and heat-shock pathways, although transcript-level evidence for a strong MMP-driven matrix remodeling signature was limited. This aligns with Chen et al.’s network analysis, which showed that in vitro exposure to Cd disrupts a highly interconnected carcinogenic signaling network involving RAS, PI3K–Akt, NF-κB, HIF-1α, Jak–STAT, and TGF-β, with key nodes like p38, JNK, STAT3, SMAD2/3, p65, AKT1, and HIF-1α [34]. Thus, the xenograft transcriptome reflects widespread Cd-induced oncogenic stress adaptation, not a single kinase cascade. Since RNA-seq does not measure phosphorylation, kinase activation events like phospho-p38 require direct biochemical validation also in vivo.

Additionally, our in vivo experiments showed that systemic Cd exposure accelerates prostate tumor establishment and growth in immunocompromised mice. Tumors appeared earlier in Cd-treated animals, and at the conclusion of the LAPC-4 xenografts experiment, these animals had significantly larger tumors, indicating that Cd creates a permissive environment for tumor progression. Conversely, Cd in the drinking water had no effect on PC-3 xenograft tumors, possibly because PC-3 cells are already highly aggressive. The LAPC-4 xenograft model reflects systemic effects of Cd exposure that are difficult to observe in isolated cell cultures, such as changes in hormone metabolism, stromal-epithelial interactions, and metabolic shifts. While 20 ppm (20 mg/L) CdCl₂ is well above the concentrations the general population encounters, this dose was selected based on Thijssen et al. [28], who used comparable concentrations (1–100 mg CdCl₂/L) as environmentally relevant chronic exposures in mice without accompanying systemic toxicity or growth impairment. Our exposure also lasted only 6 weeks, a short duration relative to chronic human exposure. Proteinuria occurs in roughly 10% of the general population even at low Cd body burden [35], so subclinical renal effects are not unique to experimental dosing.

RNA-seq analysis revealed that Cd exposure significantly reprograms gene expression in xenograft tumors. Differential expression analysis identified 158 Cd-affected genes, with a slight bias toward upregulation (95 upregulated, 63 downregulated). The five FDR-significant DEGs (Table 2) converge on disrupted cholinergic signaling, prostaglandin catabolism, and metabolic reprogramming — functions previously implicated in prostate tumor progression [36–39]. Together, the differential expression of these five genes indicates a shift toward reduced prostaglandin breakdown and altered interferon signaling. This is accompanied by increased transcriptional reprogramming and metabolism, which may contribute to a more tumor-favorable, dysregulated microenvironment. These findings support a model in which Cd fosters a proliferative, glycolytic, and inflammatory environment while simultaneously impairing oxidative metabolism and detoxification.

Although no individual TF survived FDR correction, the nominally altered regulators (Section 3.9) are enriched for cell-cycle, inflammatory, and metabolic control functions, consistent with the pathway-level enrichment patterns. Together with the CAMERA concordance analysis, these findings support coordinated pathway-level reprogramming rather than isolated gene effects. Taken together, our data support the view that Cd exposure is associated with a coordinated transcriptional program that enhances proliferation and inflammatory stress responses while suppressing mitochondrial function and detoxification, providing a plausible biological link between epidemiologic associations of Cd with PCa and the cellular behavior observed in our models.

### 4.2. Limitations and future perspectives

This exploratory study has several limitations. First, the non-orthotopic mouse model may not fully recapitulate the prostate tumor microenvironment. In addition, LAPC-4 xenografts do not metastasize after subcutaneous implantation and exhibit limited invasiveness, restricting assessment of tumor progression. More representative models of indolent, organ-confined prostate cancer are needed to better understand factors driving progression to aggressive disease.

Second, the RNA-seq analysis was limited by a small sample size (n = 7), with only five genes remaining significant after FDR correction. To address this limitation, we focused on pathway-level analyses, which revealed biologically coherent and functionally convergent changes. Future studies should include larger cohorts, clinical specimens from Cd-exposed populations, multiple Cd doses, and time-course analyses to validate and extend these findings.

Finally, our analyses were restricted to the transcriptome. Integrating proteomic, epigenomic, and metabolomic approaches would provide a more comprehensive understanding of Cd-induced biological changes and may identify robust biomarkers of exposure and disease risk.

Despite these limitations, the convergence of our in vitro, in vivo, and transcriptomic findings on enhanced proliferation, stress adaptation, and suppressed mitochondrial function supports the robustness of our conclusions and provides a solid foundation for future mechanistic and translational studies.

## 5. Conclusion

Using integrated in vitro, in vivo, and transcriptomic approaches, we demonstrate that cadmium at near-physiological levels promotes prostate cancer aggressiveness. Cd exposure induced coordinated transcriptional changes associated with proliferation, stress adaptation, and metabolic remodeling, consistent with increased 3D growth, p38 MAPK-dependent invasion, enhanced adhesion, and accelerated tumor growth. These findings provide support for the role of environmental Cd in prostate cancer progression and suggest that Cd body burden may represent a modifiable risk factor.

## Author Contributions

Conceptualization: A.K.B., M.B., G.M., and P.F.L.; Methodology: A.K.B., M.B., G.M., P.F.L., R.S., M.R., M.A.H., N.K.F., S.K., and R.P.; Software: M.A.H.; Formal analysis: M.A.H., A.K.B., M.B., G.M., P.F.L., R.S., M.R., S.K., R.P., and N.K.F.; Investigation: A.K.B., M.B., G.M., P.F.L., S.R., and R.S.; Visualization: M.A.H.; Writing of original draft: R.S., N.K.F., and M.A.H.; Writing, review and editing: A.K.B., M.B., G.M., S.R., P.F.L., R.S., and M.A.H. All authors read and approved the final manuscript.

## Data Availability Statement

Data are available upon request from the corresponding author.

## Ethics approval

All animal procedures were approved by the Animal Care Committee (ACC; IACUC equivalent) of the University of Illinois Chicago (protocol no. 18-009) and were conducted in accordance with the NIH Guide for the Care and Use of Laboratory Animals.

